# Identification and characterization of the antileishmanial activity of honokiol

**DOI:** 10.64898/2026.12.10.772839

**Authors:** Stella M. Schmelzle, Michael Kirstgen, Hicham Bouchrit, Bianca Walber, Saskia Wolf, Marie-Sophie Philipp, Katrin Bagola, Joachim Geyer, Ger van Zandbergen

**Author notes:** E-mail addresses: SMS, MK, HB, BW, SW, MSP, JG.

## Abstract

Leishmaniasis is a neglected tropical disease caused by the protozoan parasite *Leishmania spp.* Treatment options against leishmaniasis are limited and increasing drug resistances show the urgent need for new therapies. Arylmethylamino steroids are a class of compounds that were previously shown to be highly active against *Plasmodium* and *Schistosoma.* Here, we show that 1o, the lead compound of the arylmethylamino steroids, also exhibits antileishmanial activity. Due to the known low oral bioavailability of 1o, and in order to identify compounds with a comparable active center, we employed a quantitative structure-activity relation (QSAR) and compiled a pharmacophore model based on antimalarial activity of arylmethylamino steroids. From the APExBIO DiscoveryProbe™ FDA-approved Drug Library, several approved drugs or active substances were identified to fit the model and to affect the viability of *Leishmania* promastigotes or axenic amastigotes, as determined by an MTT assay. Four of these compounds exhibited low cytotoxicity in human host macrophages at concentrations effective against the parasites. Honokiol, a lignan isolated from the bark of *Magnolia*, showed antileishmanial activity against fluorescent intracellular parasites, after infection of human macrophages with *L. major* or *L. donovani* as measured by flow cytometry. Increased ROS generation in honokiol-treated parasites indicates dysfunction of the kinetoplastid’s single mitochondrion. In summary, our drug library screening for substances with comparable active center to 1o led to the identification of honokiol as antileishmanial compound with known pharmacokinetics that has previously shown big potential for its use in different medical conditions, and is a promising candidate for effective treatment of leishmaniasis.

**Graphical abstract:** 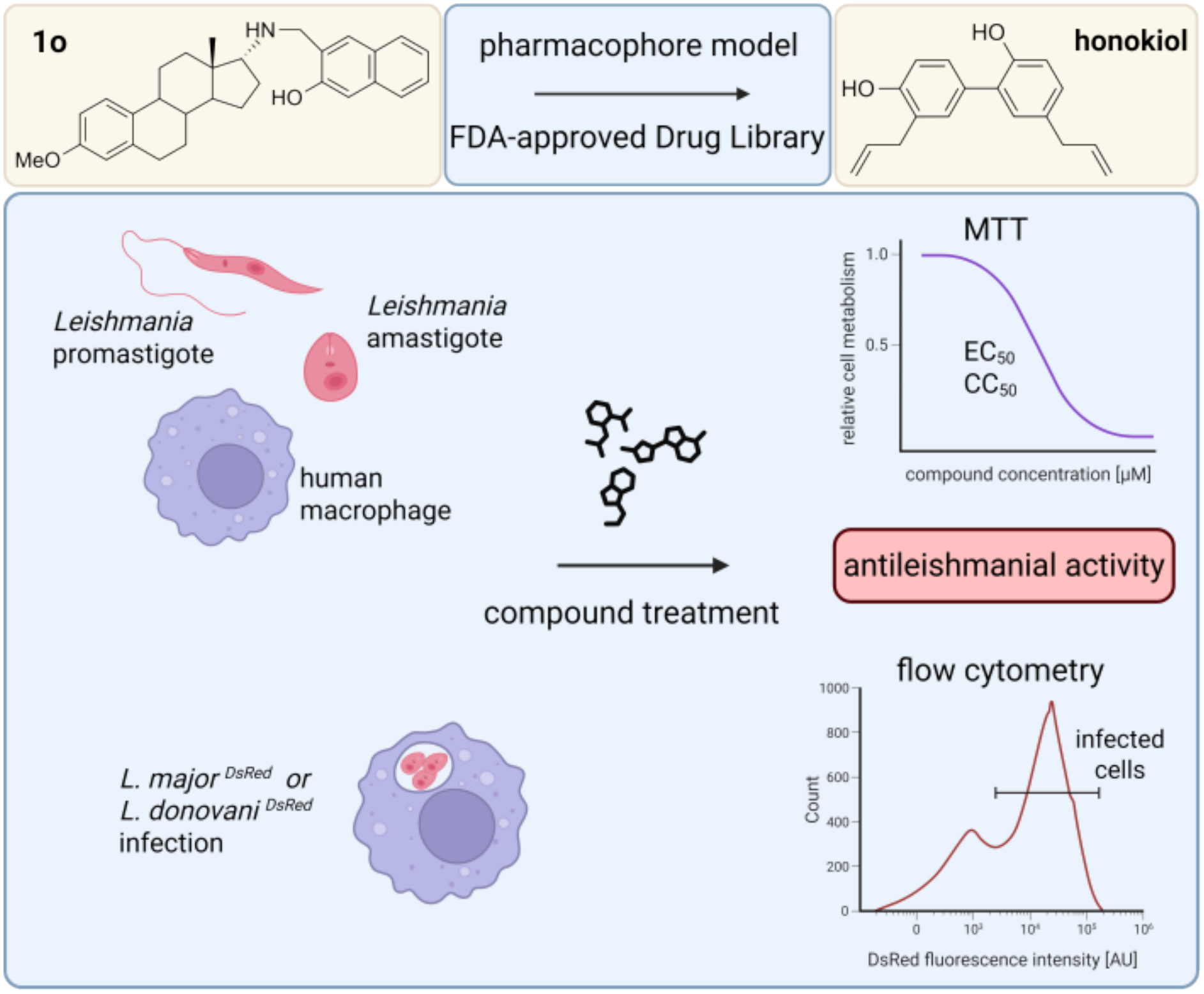

Created in BioRender. Bagola, K. (2026) https://BioRender.com/ex3k334

## Background

Leishmaniasis, a group of neglected tropical diseases, is caused by the protozoan parasite *Leishmania spp.*, which are zoonotically transmitted by female phlebotomine sandflies. *Leishmania* parasites undergo a diphasic life cycle: as flagellated promastigotes, they proliferate in the sandfly midgut and are transmitted to mammals during a blood meal. Parasites then differentiate into non-motile amastigotes after their uptake into phagolysosomes of macrophages. The clinical presentation of leishmaniasis varies depending on the infecting *Leishmania* species, and can manifest in several forms: Cutaneous leishmaniasis is most widespread with an estimated up to 1 million annual infections and is characterized by skin lesions that leave permanent scars [1]. Visceral leishmaniasis, affects the inner organs and is highly lethal. About 90,000 cases do occur each year [2], and even non-lethal infections can lead to late complications, termed Post-kala-azar dermal leishmaniasis, marked by rashes. Mucocutaneous leishmaniasis causes destruction of mucous tissues. Leishmaniasis is a significant public health burden in many regions of South America, Africa, the Middle East, and Central to South Asia, where over 1 billion people are at risk. Its prevalence is often exacerbated by poor socioeconomic conditions and environmental changes [2].

To date, no human vaccine has been approved to prevent leishmaniasis, and infections have to be treated upon disease outbreak. Current chemotherapies, dependent on the patient’s immune status and the causative *Leishmania* species, are based on a small set of drugs that all face severe drawbacks [3]. Pentavalent antimonials, amphothericin B and pentamidin have to follow a complex treatment regimen by injections and can cause severe side effects. Lipid formulations of amphotericin B improve treatment success but their high costs prevent extensive use [4]. Miltefosine, an alkylphospholipid originally developed as antineoplastic drug, was the first orally available antileishmanial drug but exhibits teratogenic potential and faces the high emergence of resistant parasite strains [5–9]. To enhance therapeutic regiments, combination therapies for available treatments are being tested [10].

To identify novel molecular entities as antileishmanials, diverse compound classes have been tested for activity, including many plant-derived extracts [3] and inhibitors modelled for target specificity [11]. Identification of validated drug targets include manifold proteins, amongst others bromodomain factor 5 [12], subtilisin [13], cytochrome bc_1_ [14] and *N*-Myristoltransferase [15]. However, only very few drugs are currently in clinical trial pipelines to facilitate future oral treatments [16].

Arylmethylamino steroids are a class of characterized novel antimicrobial and antiparasitic compounds that shows high activity against *Plasmodium* and *Schistosoma* [17]. However, this compound class has drawbacks in oral bioavailability [17]. The exact mode of action and the binding target remains elusive but the broad activity indicates a conserved target. To rationally predict candidates with proposed similar antiparasitic activity from different chemical classes, a pharmacophore model was generated based on different active arylmethylamino steroids and used to screen the DiscoveryProbe™ FDA-approved Drug Library. 24 hit compounds were experimentally tested for their antileishmanial activity, including tests on *Leishmania major* as causative agent of cutaneous leishmaniasis and *Leishmania donovani* as causative agent of visceral leishmaniasis in *in vitro* human macrophage infections. Although the *in silico* pharmacophore model was based on *Plasmodium* data, we identified novel active compounds on *Leishmania* promastigotes or axenic amastigotes. One of these compounds, honokiol, showed significant activity against intracellular *Leishmania.* This primary bioactive component derived from *Magnolia* is used in traditional Chinese and Japanese medicine and described to have anti-microbial, anti-inflammatory and anti-cancer effects [18]. Overall, this approach gives new insight into the use of pharmacophore models to enhance and accelerate identification of novel antileishmanial compounds for application of already known active compounds or drugs.

## Methods

### *L. major* parasite culture

*Leishmania major* (MHOM/IL/81/FEBNI) promastigotes were maintained as previously described [19]. Logarithmic phase (logPh) promastigotes were taken from a culture 3 days post passaging. Axenic amastigotes [20] were differentiated in 24-well tissue culture plates and further maintained in conditioned, sterile-filtered medium. Parasites expressing DsRed as fluorescent marker were grown under permanent selection pressure of 20 µg/ml Hygromycin B Gold (InvivoGen) as promastigotes.

*Leishmania donovani* (MHOM/ET/67/HU3 Z18) were provided by The *Leishmania* Collection in Montpellier, France and cultured in M199 medium supplemented with 2.2 g/l NaHCO_3_, 40 mM HEPES, 0.1 mM Adenine, 1.2 mg/l Biopterin, 10% FCS and 0.0025% Hemin. A total of 0.3x10^6^ viable promastigotes/ml were seeded for passaging and cultivated at 26 °C, 5% CO_2_ in a humidified atmosphere for up to 8 passages. Promastigotes expressing DsRed as fluorescent marker were grown under permanent selection pressure of 30 µg/ml Hygromycin B Gold. 3 days after passaging amastigotes were differentiated in conditioned, sterile-filtered medium (RPMI supplemented with 2 mM Glutamine, 20% FCS and 20 mM MES) at a pH of 5.5 and incubated at 37 °C, 5% CO_2_ in a humidified atmosphere for 4 days.

### Human monocyte-derived macrophage (hMDM) generation

Human primary cells were incubated at 37 °C, 5% CO_2_ in a humidified atmosphere. Peripheral mononuclear cells (PBMC) were isolated from buffy coats of anonymized, healthy human donors (German Blood Donation Service, Frankfurt am Main) as described in [21]. Monocytes were separated by plastic adherence in complete medium supplemented with 1% human serum (Sigma-Aldrich) for 60-90 min. Differentiation to macrophage phenotypes was induced by further cultivation with 30 ng/ml GM-CSF (Sanofi) for 5-7 days.

### Infection of hMDM

Differentiated macrophages were infected with *L. major^DsRed^* or *L. donovani^DsRed^* axenic amastigotes at a multiplicity of infection (MOI) of 2 for 3 h at 37 °C before remaining extracellular parasites were removed by washing. If applicable, compounds were added as indicated.

After the specified time post infection (pi) or post treatment (pt), macrophages were additionally stained with 1:1000 SYTOX Blue or SYTOX Green (Invitrogen) as viability marker shortly before analysis. Infection rate [%] was quantified as DsRed positivity of viable, single cells by flow cytometry on either LSRII, Symphony A3 or LSRFortessa Cell Analyzer (all BD Bioscience). Parasite burden was determined as mean fluorescence intensity (MFI) of single, viable, infected macrophages.

### Viability determination using MTT assay

An amount of 4-5×10^6^ *Leishmania* was treated with increasing concentrations of the test compounds for the specified time. Alternatively, 0.1×10^6^ hMDM were treated. Metabolic rate of parasites or hMDM was colorimetrically determined by turnover of 1.1 mM Thiazolyl blue tetrazolium bromide (MTT, abcam) in phenolred-free RPMI (Sigma-Aldrich) for 4 h at 27 °C for parasites or 37 °C for hMDM. Insoluble formazan crystals were resuspended in DMSO (AppliChem PanReact). Specific formazan absorbance was measured at 540 nm with a ClarioStarPlus microplate reader. Absorbance at 700 nm was included as unspecific reference wavelength. Obtained values were blanked to a sample containing parasites but no MTT. Relative cell metabolism representing viability was calculated by normalizing to the DMSO control.

### Measurement of reactive oxygen species

*L. major^DsRed^* logarithmic phase promastigotes or axenic amastigotes were seeded at a concentration of 1×10^6^ parasites in 100 µl liquid medium or conditioned amastigote medium, respectively, and were treated with 10-50 µM honokiol, compound 1o or miltefosine for 3 h. After washing with PBS, parasites were stained with 100µl of 1 µM H_2_DCFDA (2’,7’-dichlorofuorescein diacetate, Sigma-Aldrich) in PBS for 20 min at 27 °C (promastigotes) or 33 °C (axenic amastigotes) before subsequent incubation in medium for 10 min. After washing in PBS for 5 min, samples were analyzed by flow cytometry.

### Compounds

All test compounds were obtained from Sigma-Aldrich (Taufkirchen, Germany) if not stated otherwise. Silmitasertib sodium salt was obtained from TargetMol (Boston, MA, USA), MLN9708 from Cayman Chemicals (Ann Arbor, MI, USA). All compounds were dissolved in DMSO and used in specified concentrations. Accordingly, for treatment of parasites or hMDM, we also included a control treatment with DMSO only.

### Pharmacophore model

Based on a set of 16 arylmethylamino steroids that showed antiplasmodial effects with IC_50_ < 1 µM activity [17], a common feature pharmacophore model was generated as previously described in detail [22]. Briefly, the software MAESTRO Molecular Modeling Interface (Version 12.2) of SCHRÖDINGER (New York City, NY, USA) was used. First, all 2D structures were imported as sd-files into the MAESTRO Molecular Modeling Interface and were cured and standardized using LigPrep with standard settings. The pharmacophore model was generated with the PHASE tool with standard settings. Finally, the APExBIO DiscoveryProbe™ FDA-approved Drug Library that consists of 2,320 bioactive molecules that have been clinically approved or were listed in recognized pharmacopeias was screened. In total 24 compounds with full coverage of the pharmacophore features were selected from the hit list based on availability and expenses.

### Statistics

Figures were created using GraphPad Prism v9.5.0 (GraphPad Software) and display mean values and standard deviation. Significance tests were used as specified and denoted as * p ≤ 0.05, ** p ≤ 0.01, *** p ≤ 0.001, **** p ≤ 0.0001. Half-maximal effective concentration (EC_50_) was calculated by non-linear 4-parameter regression with constraints bottom and EC_50_ ≥ 0 and stated as ± asymptotic 95% confidence interval (CI).

## Results

### Arylmethylamino steroid 1o shows antileishmanial activity

To verify antileishmanial activity of the lead arylmethylamino steroid 1o, *L. major* promastigotes and axenic amastigotes were cultivated with increasing 1o concentrations for 48 h. As demonstrated by assessing the parasites’ metabolic activity, the compound efficiently reduced parasite viability with half-maximum effective concentration (EC_50_ ± 95% CI) in the low µM range (4.76 ± 0.85 µM) for promastigotes (Fig. 1a). The compound was measured to be less efficient on axenic amastigotes, with an EC_50_ of 14.33 ± 4.74 µM.

**Figure 1:**
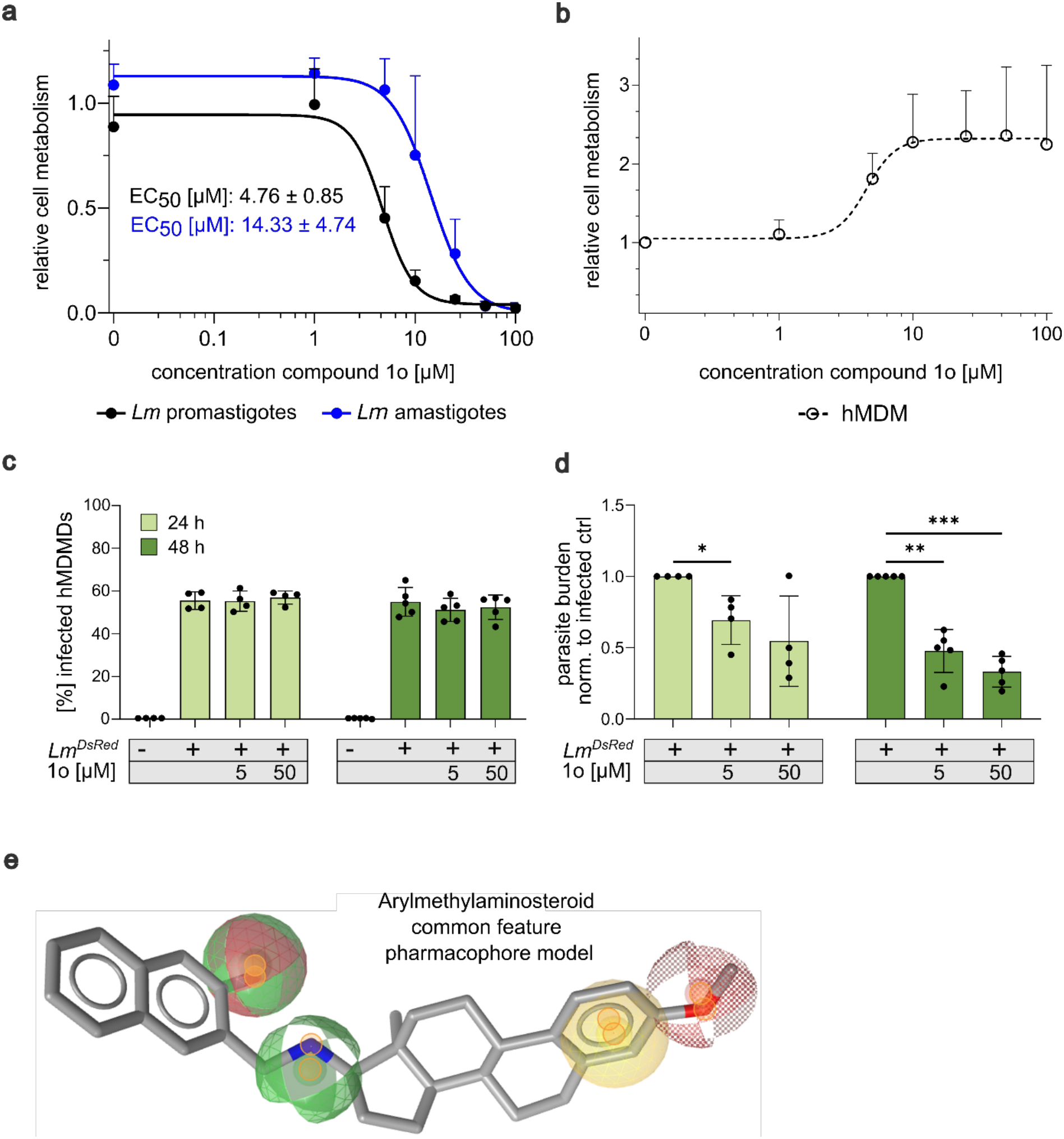
Leishmanicidal activity and macrophage cytotoxicity of arylmethylamino steroid 1o. **a** 5x10^6^ *L. major* (*Lm*) promastigotes or axenic amastigotes were treated with increasing concentrations of 1o for 48 h before cellular metabolic activity was assessed using an MTT assay. Corrected absorbance values were normalized to a 0.75% DMSO treatment control. n=5 mean + SD, non-linear 4-parameter regression (Tab. S1). **b** 0.1x10^6^ hMDMs were treated with increasing concentrations of 1o for 48 h before cellular metabolic activity was assessed using an MTT assay. Corrected absorbance values were normalized to the 1% DMSO control (ctrl). n=4 from three independent experiments, mean + SD, non-linear 4-parameter regression. **c** Infection rate of hMDMs infected with *L. major^DsRed^ (Lm^DsRed^)* amastigotes with a multiplicity of infection 2 (MOI 2) for 3 h before extracellular parasites were washed away and compounds in indicated concentrations were added and incubated for another 21 and 45 hours post infection (pi). **d** *L. major^DsRed^* relative parasite burden of infected hMDM, normalized to the infected, untreated control. n=4-5 donors in three independent experiments, mean ± SD, two-way ANOVA with Dunnett’s multiple comparison test. **e** The most active arylmethylamino steroid, 1o, is shown aligned to the common feature pharmacophore model.

Macrophages are the ultimate host cells for the intracellular *Leishmania* to replicate in the human body. Hence, in order to efficiently clear an intracellular infection, a suitable drug has to permeate the macrophage without killing it. Consequently, we tested human monocyte-derived macrophages (hMDM), differentiated with granulocyte-macrophage colony-stimulating factor (GM-CSF), for potential cytotoxicity upon treatment with increasing 1o concentrations using an MTT assay. In contrast to antileishmanial activity, no clear dose-dependent cytotoxic effects were observed (Fig. 1b). Rather, 1o induced an increase in cellular metabolism that likely is linked to increased glycolysis [23].

As 1o does not seem to harm macrophages at the tested concentrations, we set up an *in vitro* infection of human primary macrophages with *Leishmania* in order to assess 1o efficacy on intracellular parasites. Upon 1o treatment of *L. major^DsRed^*-infected macrophages, the compound was shown to reduce relative parasite burden, whereas infection rate was not significantly reduced compared to the untreated control (Fig. 1c, d). This effect was more pronounced at 48 h pi than at 24 h pi, and a dose-dependent increase of effect magnitude from 5 to 50 µM compound could be observed. Absolute parasite burden increased from 24 h to 48 h pi for untreated cells but 1o treated samples did not (Fig. S1).

### A common feature pharmacophore model followed by a drug library screen reveals further potential antileishmanial compounds

Although we could show 1o to reduce the amount of intracellular *Leishmania*, drugs belonging to arylmethylamino steroids turned out to exhibit very poor oral bioavailability [17]. In order to identify molecules with proposed antileishmanial activity from different chemical classes, we generated a common feature pharmacophore model based on 16 antiplasmodial arylmethylamino steroids [17]. The most active arylmethylamino steroid compound 1o aligned to this pharmacophore model is depicted in figure 1e. Subsequently, employing this model, the APExBIO DiscoveryProbe™ FDA-approved Drug Library was virtually screened for compounds fulfilling all pharmacophore features, and 24 compounds from the top hit list were used for experimental validation. In a first step, all compounds were tested in a single-dose setup to select compounds with leishmanicidal activity on both *Leishmania* life cycle stages (Fig. 2). We found 10 compounds to limit *L. major* relative viability to ≤ 0.5 at 20 µM for promastigotes, and seven compounds were active on amastigotes, including 4 that were active on both. This equals to about 50% hit identification with most hits showing a tendency for either life cycle stage.

**Figure 2:**
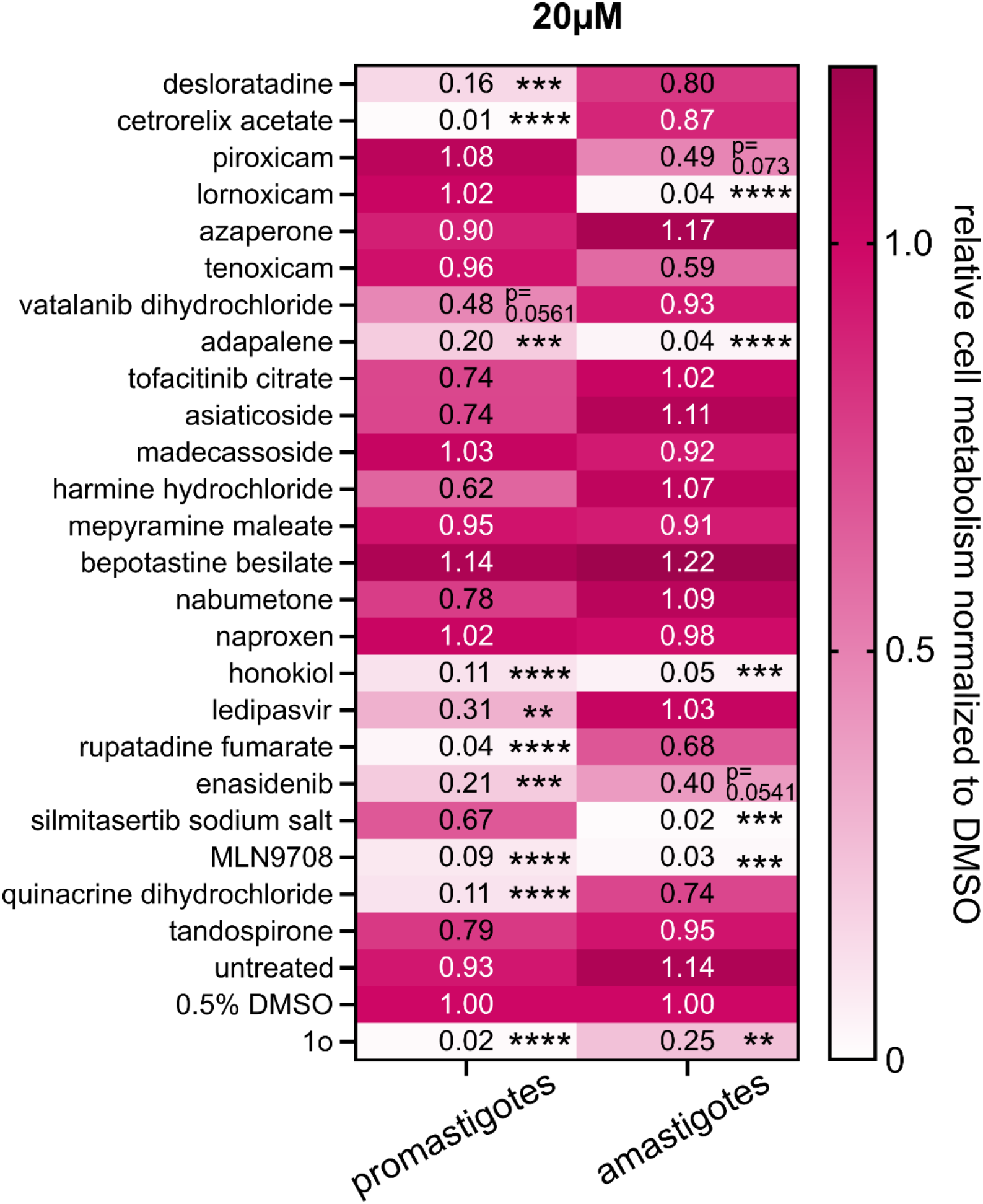
Identification of pharmacophore model-derived compounds with antileishmanial activity. *L. major* promastigotes or axenic amastigotes were treated with 20 µM of specified compounds for 72 h. Corrected absorbance values were normalized to the 0.5% DMSO control. n=3, one-way ANOVA with Dunnett test.

### Candidate compounds with selectivity for parasites over their host

Ranked by their activity against promastigotes or axenic amastigotes at 20 µM, the overall most active compounds were selected for dose-response experiments with up to 75 µM on *Leishmania* (Tab. 1).

**Table 1:** Summary of pharmacophore-derived compounds, information derived from DrugBank 6.0 [24]

|  | **Human target** | **Approved indication** | **Administration route** | **Plasma levels** | **Antipathogenic effects** | **Literature** |
|---|---|---|---|---|---|---|
| **Cetrorelix acetate** | Gonadotropin-releasing hormone receptor | Premature ovulation prevention | Subcutaneous | C<sub>max</sub> 51.7 ng/ml [25]; ~36.13 nM |  | [26] |
| **Lornoxicam** | Prostaglandin G/H synthases | Mild to moderate pain, rheumatoid arthritis and osteoarthritis | Oral | C<sub>max</sub> 681.5 ng/ml [27] ~1.83 µM |  | [28] |
| **Adapalene** | Retinoic acid receptors | Acne vulgaris | Topical | C<sub>max</sub> 0.553 ng/ml [29] ~1.34 nM | *L. panamensis* [30] | [31] |
| **Honokiol** | Prostaglandin G/H synthases, lipoxygenase | In trials for anti-tumorigenic, anti-inflammatory and neuroprotective effects | Various |  | Several [32, 33] | [34] |
| **Rupatadine fumarate** | Histamine H1 receptor & platelet activating factor | Rhinitis, urticaria | Oral | 2.2 ng/ml [35] ~4.14nM | Mycobacteria [36], *Schistosoma mansoni* [37] | [38] |
| **Silmitasertib sodium salt** | Casein kinase II | In trials for several tumors | Oral |  | Anti-fungal [39] | [40] |
| **MLN9708** | Proteasome subunit β5 | multiple myeloma | Oral | 73.6 ng/ml [41] ~142.33 nM | *Babesia* [42] (Ixazomib) | [41] |

Cetrorelix acetate, a gonadotropin-releasing hormone receptor antagonist [26] and rupatadine fumarate, a histamine H1 antagonist [38], showed toxic effects on *L. major* promastigotes, but not on axenic amastigotes (Fig. 3a, b). Adapalene, a retinoic acid receptor agonist [31] and silmitasertib sodium salt, a casein kinase II inhibitor [40], preferentially killed *L. major* amastigotes but also promastigotes at higher concentrations (Fig. 3c, d). Lornoxicam, a prostaglandin G/H synthase inhibitor [28], exhibited specificity on *L. major* amastigotes with no significant effect on promastigotes (Fig. 3e).

**Figure 3:**
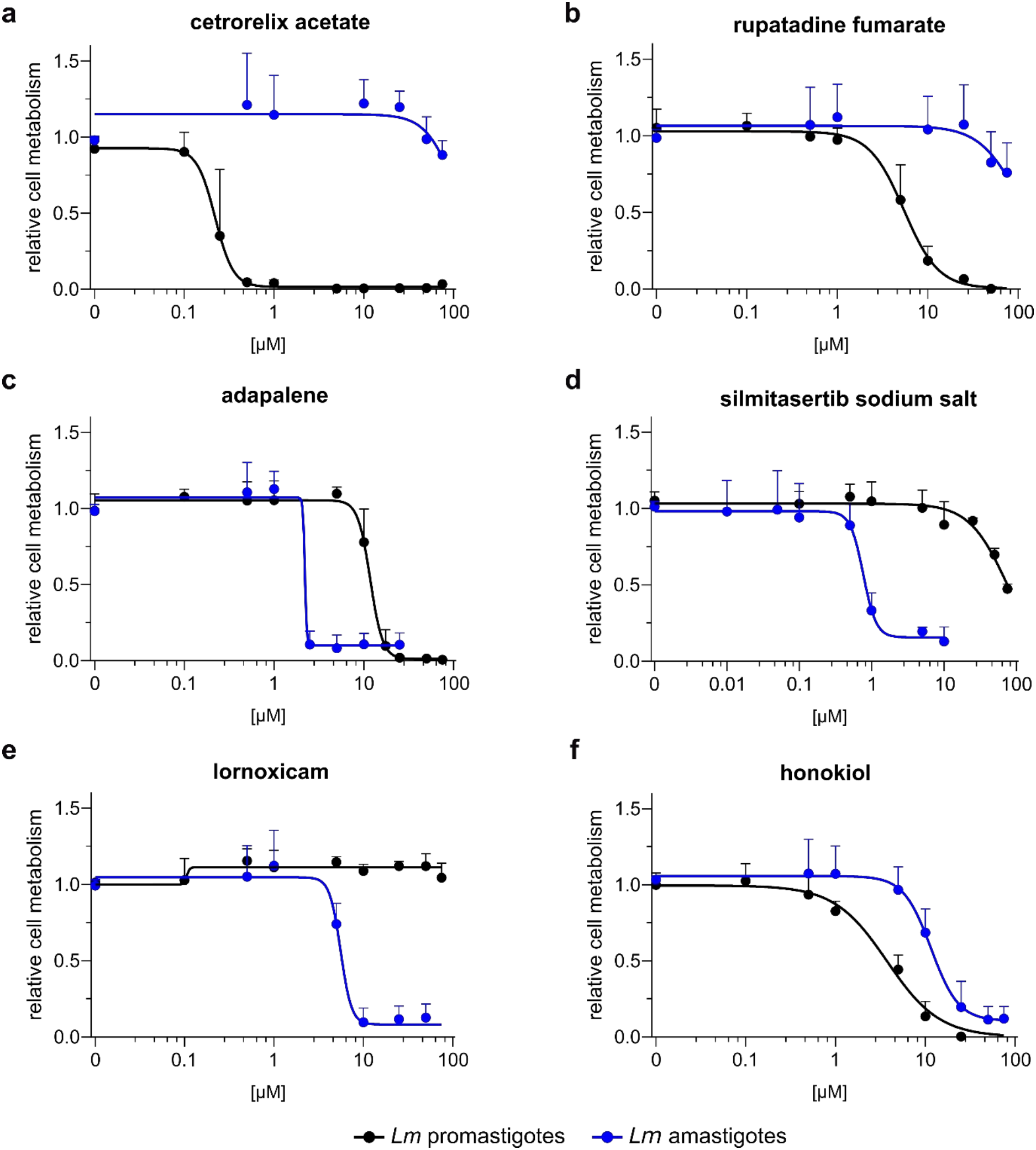
Dose-dependent antileishmanial activity of pharmacophore model-derived compounds on *L. major*. *L. major* promastigotes or axenic amastigotes were treated with increasing concentrations of specified compounds for 72 h with constant 0.75% DMSO content. Corrected absorbance values were normalized to the untreated control. **a** Cetrorelixacetate, **b** rupatadine fumarate, **c** adapalene, **d** silmitasertib sodium salt, **e** lornoxicam, **f** honokiol; n=3, mean+SD, 4-parameter non-linear regression (Tab. S2).

Honokiol, a prostaglandin G/H synthase inhibitor [34], exhibited a lower EC_50_ for promastigotes than for amastigotes (Fig. 3f). Most EC_50_ values against *L. major* amastigotes were determined in the high nanomolar or low micromolar range (Tab. 2). Honokiol had the highest predictable EC_50_ on axenic amastigotes at 11.59 µM.

**Table 2:** EC_50_, CC_50_ and selectivity indices (SI) for pharmacophore-derived compounds on *L. major* or hMDM, ± 95% confidence interval.

| [µM] | **EC<sub>50</sub>**<br>***Lm* Pro** | **EC<sub>50</sub>**<br>***Lm* Ama** | **CC<sub>50</sub>**<br>**hMDM** | **SI**<br>**hMDM/*Lm A*ma** |
|---|---|---|---|---|
| **Cetrorelix acetate** | 0.22 ± 0.05 | >75 | >75 | na |
| **Lornoxicam** | >75 | 5.57 ± 1.84 | >75 | >13.46 |
| **Adapalene** | 11.8 ± 1.46 | 2.2 | 49.38 | 22.41 |
| **Honokiol** | 3.75 ± 1.15 | 11.59 ± 3.34 | 51.09 | 4.41 |
| **Rupatadine fumarate** | 5.44 ± 1.07 | >75 | >75 | na |
| **Silmitasertib sodium salt** | >75 | 0.77 ± 0.21 | 3.88 ± 2.2 | 5.07 |

Regarding viability of hMDM upon treatment with the different compounds, neither cetrorelix acetate nor rupatadine fumerate did show pronounced cytotoxicity on macrophages, even at 100 µM concentrations (Fig. 4a, b). Adapalene and silmitasertib sodium salt exhibited cytotoxic effects starting in the low micromolar range (Fig. 4c, d) and with CC_50_ values of about 49 µM or 4 µM, respectively (Tab. 2). Similar to cetrorelix acetate, lornoxicam caused only slight cytotoxicity at concentrations around 100 µM (Fig. 4e). The CC_50_ of honokiol was approximately 51µM but cytotoxic effects were not measured up to 25µM (Fig. 4f, Tab.2).

**Figure 4:**
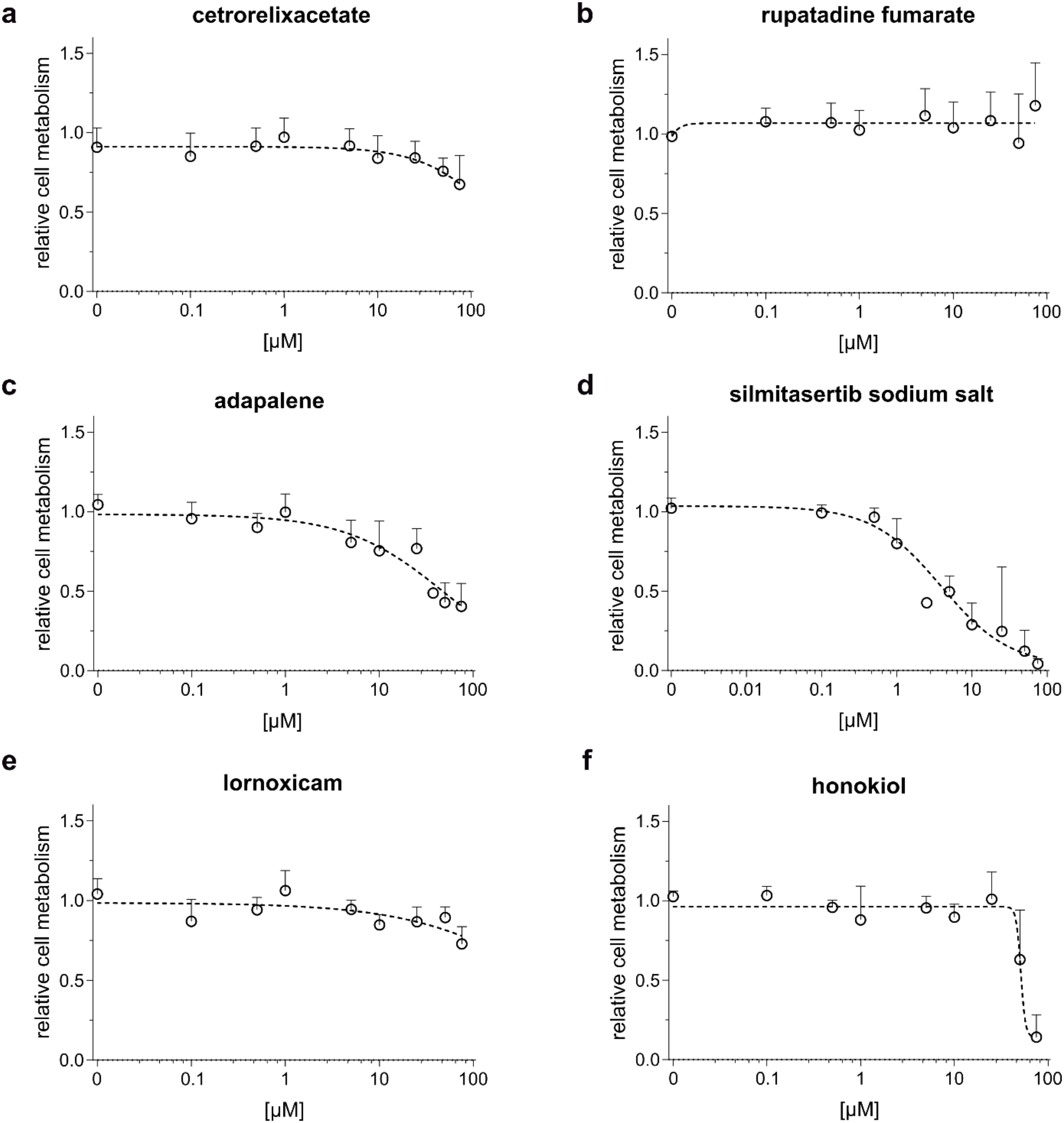
Cytotoxic effects of pharmacophore model-derived compounds on hMDM. hMDMs were treated with increasing concentrations of specified compounds for 72 h with constant 0.75% DMSO content. Corrected absorbance values were normalized to the untreated control. **a** Cetrorelixacetate, **b** rupatadine fumarate, **c** adapalene, **d** silmitasertib sodium salt, **e** lornoxicam, **f** honokiol; n=5-7 donors (hMDM) in 3-4 independent experiments, mean+SD, 4-parameter non-linear regression (Tab. S2).

Another selected compound, MLN9708, a proteasome subunit β5 inhibitor [43], also highly effectively killed *L. major* amastigotes (EC_50_ 0.023 ± 0.01 µM) and promastigotes (EC_50_ 1.51 ± 0.4 µM) (Fig. S2). However, while MLN9708 showed cytotoxic effects on human macrophages at around 0.55 µM in an MTT assay, concentrations of 0.025 µM or 0.1 µM already clearly decreased macrophage viability when measured employing viability stains and flow cytometry. Hence, MLN9708 was not further investigated.

Selectivity of the six promising compounds was calculated as selectivity index (SI) for half-maximal cytotoxicity (CC_50_) on hMDM over half-maximal effective concentration (EC_50_) on *L. major* axenic amastigotes: 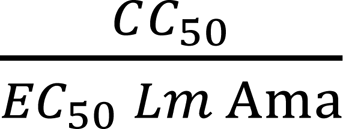 (Tab. 2). An SI of > 5 to >10 can be considered as sufficient to progress *in vitro* determination of lead compounds [44, 45]. Applying this approximation, four compounds from dose-response experiments were selective for *L. major*. Adapalene and lornoxicam were each stated with an SI of >10, and for silmitasertib sodium salt, we determined an SI of 5. Although honokiol exhibited the lowest SI of roughly 4, it was included in further characterization.

### Honokiol exhibits leishmanicidal activity towards intracellular *L. major and L. donovani*

To assess their antileishmanial activity in *in vitro*-infected hMDM, the four selected compounds were applied on established infections with axenic amastigotes to exclude a potential influence of promastigote-to-amastigote transition. For each compound, we chose two different concentrations: a lower concentration in the range of the previously calculated EC_50_ on amastigotes, and a 2- to 5-fold higher concentration which did not show cytotoxic effects on hMDM.

The hMDM, infected with *L. major^DsRed^* amastigotes, were treated with the compounds for 24 h or 72 h. Subsequently, they were analyzed for infection rate as well as parasite burden by flow cytometry. Similar to compound 1o, no differences in infection rate were observed after treatment with the different compounds (Fig. 5a). 24 h post-treatment (pt), a significant reduction of the parasite burden was determined upon treatment with the high dose of honokiol. This effect was even more prominent 72 h pt with around 40% reduction of the parasite burden compared to untreated control. Absolut parasite burden showed a clear increase in untreated controls comparing 24 h and 72 h pt, while honokiol-treated samples showed no increase and remained on the same level as after 24 h pt (Fig. S3a). When comparing the antileishmanial potential of honokiol with that of the drug miltefosine, the latter tended to decrease the infection rate only slightly more after 48 h or 72 h of treatment (Fig S3b). In terms of parasite burden, honokiol and miltefosine were equally effective after 24 h of treatment, however, miltefosine revealed significantly stronger leishmanicidal effects at later time points (Fig S3c, d). In case honokiol is less effective due to a more rapid intracellular degradation than miltefosine, it might be worth testing consecutive honokiol administrations.

**Figure 5:**
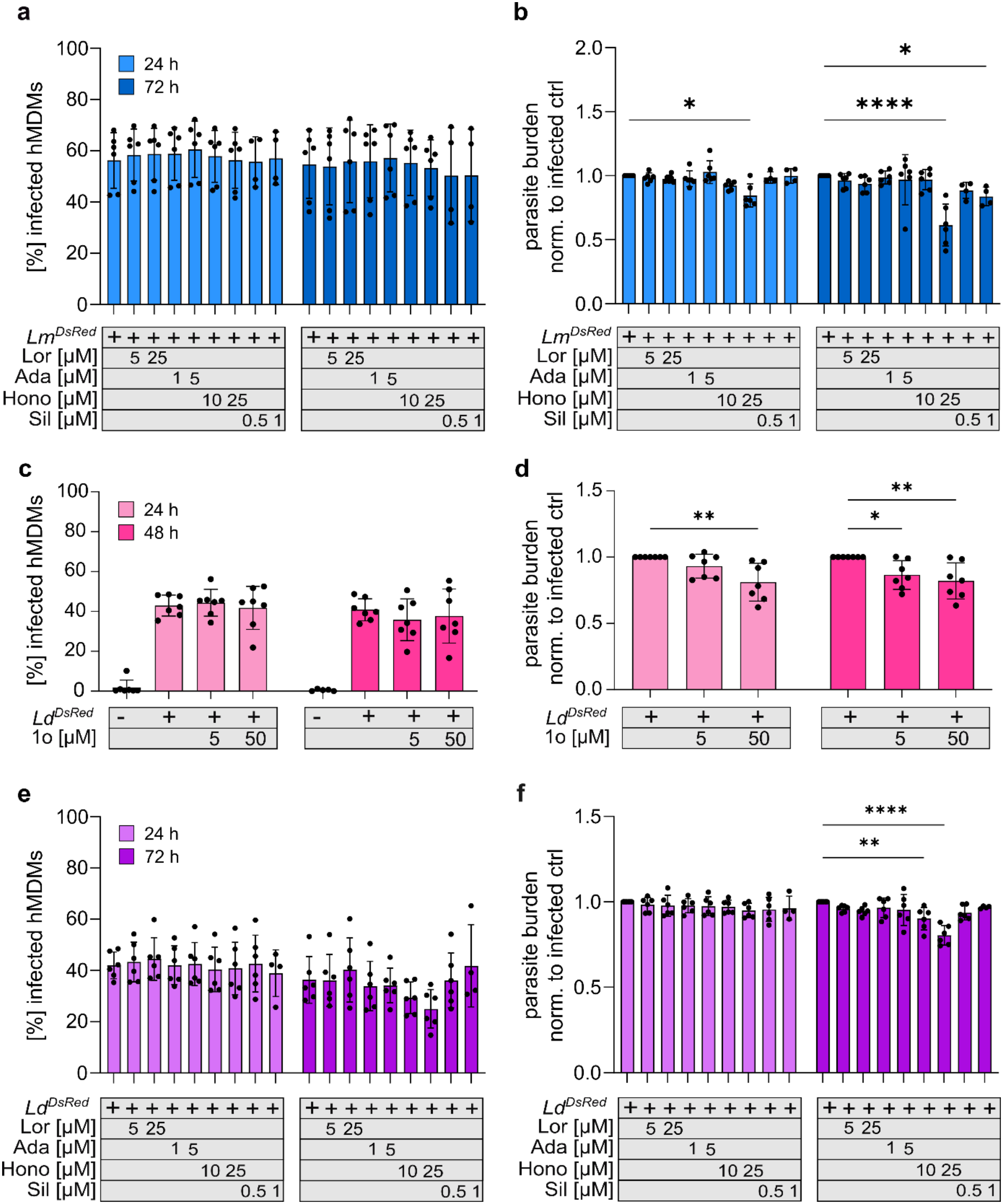
Efficacy of pharmacophore-derived compounds on *in vitro L. major-* or *L. donovani-*infected hMDMs. hMDMs were infected with *L. major^DsRed^* amastigotes (MOI 2) for 3 h before extracellular parasites were removed and compounds in indicated concentrations were added and incubated for another 24 h or 72 h. Infection rate and relative parasite burden were determined by quantifying DsRed signal of single, viable macrophages in flow cytometry. Lor: lornoxicam, Ada: adapalene, Hono: honokiol, Sil: silmitasertib sodium salt. **a** *L. major^DsRed^* infection rate of hMDM. **b** *L. major^DsRed^* relative parasite burden of infected hMDM normalized to the infected, untreated control. **c** Infection rate and **d** relative parasite burden of *L. donovani*-infected hMDMs after treatment with arylmethylamino steroid compound 1o. **e** Infection rate and **f** relative parasite burden of infected hMDMs after treatment with pharmacophore-derived compounds. n=4-7 donors in three independent experiments, mean ± SD, two-way ANOVA with Dunnett’s multiple comparison test.

Besides honokiol, also silmitasertib sodium salt showed a reduction in parasite burden but weaker than honokiol, with only 27% reduction of parasite burden 72 h pt (Fig. 5b). Here, the absolute parasite burden decreased in comparison to untreated control but an increase from 24 h to 72 h could still be observed (Fig. S3a). Hence, honokiol and silmitasertib impede or impair the intracellular replication of *L. major* in human primary macrophages, respectively. In contrast, lornoxicam and adapalene showed no or only a slight decrease of parasite burden compared to the untreated control.

*L. major* is one of the Old World *Leishmania* species causing cutaneous leishmaniasis. In respect to potential treatment options for the clinically more severe visceral leishmaniasis, we wanted to investigate whether some of the compounds might also be effective against *L. donovani.* By employing *L. donovani* in the macrophage infection experiment, we observed similar antileishmanial effects of the compounds as compared to *L. major* infection. Treatment of *L. donovani^DsRed^ -*infected hMDM with arylmethylamino steroid1o did not significantly alter the infection rate but led to a 10-20% reduction in relative parasite burden 24 h and 48 h pt (Fig. 5c, d, Fig. S4a). However, the effects on *L. donovani* were not as pronounced as for *L. major* (Fig. 1b, c). When testing the four selected compounds from the pharmacophore model on *L. donovani^DsRed^-*infected macrophages, a trend for lower infection rate and a significantly reduced relative parasite burden was observed after 72 h of treatment with 10 µM or 25 µM honokiol (Fig. 5e, f), which is also apparent in absolute parasite burden (Fig. S4b). Similar to *L. major^DsRed^*, general infection rate in untreated *L. donovani^DsRed^*-infected hMDM did not significantly change over a time course of 72 h. However, in contrast to *L. major^DsRed^*, *L. donovani^DsRed^* did not seem to proliferate inside the macrophages from the 3 h or 24 h to the 72 h timepoint (Fig. S4b and Fig. S5a, b). Thus, the reduction in infection rate (honokiol approx. 25% vs. untreated approx. 36%) and parasite burden after 72 h of honokiol treatment is likely due to killing of *L. donovani^DsRed^* intracellular parasites. The compounds silmitasertib sodium salt, lornoxicam and adapalene did not affect parasite burden of infected hMDM.

### Honokiol induces oxidative stress in *Leishmania major*

Honokiol has previously been shown to interfere with mitochondrial bioenergetic functions [46, 47]. Besides metabolic failure, mitochondrial dysfunction leads to increased generation of reactive oxygen species (ROS) and induction of cell death. As *Leishmania* parasites belong to the group of Kinetoplastida and rely on a single specialized mitochondrion for energy production and cellular balance, honokiol might affect them at lower concentration than their host cells.

In order to test the induction of oxidative stress by honokiol, we measured the generation of ROS in *L. major* promastigotes or axenic amastigotes. Treatment of promastigotes with 50 µM honokiol for 3 h led to an average of 20.3 % of ROS-positive parasites, which was only slightly less than treatment with 10-50 µM of the antileishmanial drug miltefosine (22.7-29.7 %) and significantly higher than in the untreated control (∼2.2 %). Interestingly, the arylmethylamino steroid 1o did not increase ROS production in promastigotes in the tested concentrations (Fig. 6a, b). When examining ROS generation in axenic amastigotes, we noticed that, even in untreated conditions, all parasites were measured positive for ROS (Fig. 6c). This is probably due to the metabolic reorganization of the parasite in the amastigote stage, as described before [48, 49]. Nevertheless, by analyzing the mean fluorescence intensity (MFI) of ROS-positive amastigotes, we found that honokiol treatment clearly tended to induce more ROS than 1o or miltefosine (Fig. 6d). Hence, parasite death upon honokiol treatment can at least partially be assigned to oxidative stress induction, and it likely is also the cause for impaired survival or proliferation of *Leishmania* in their host macrophages.

**Figure 6:**
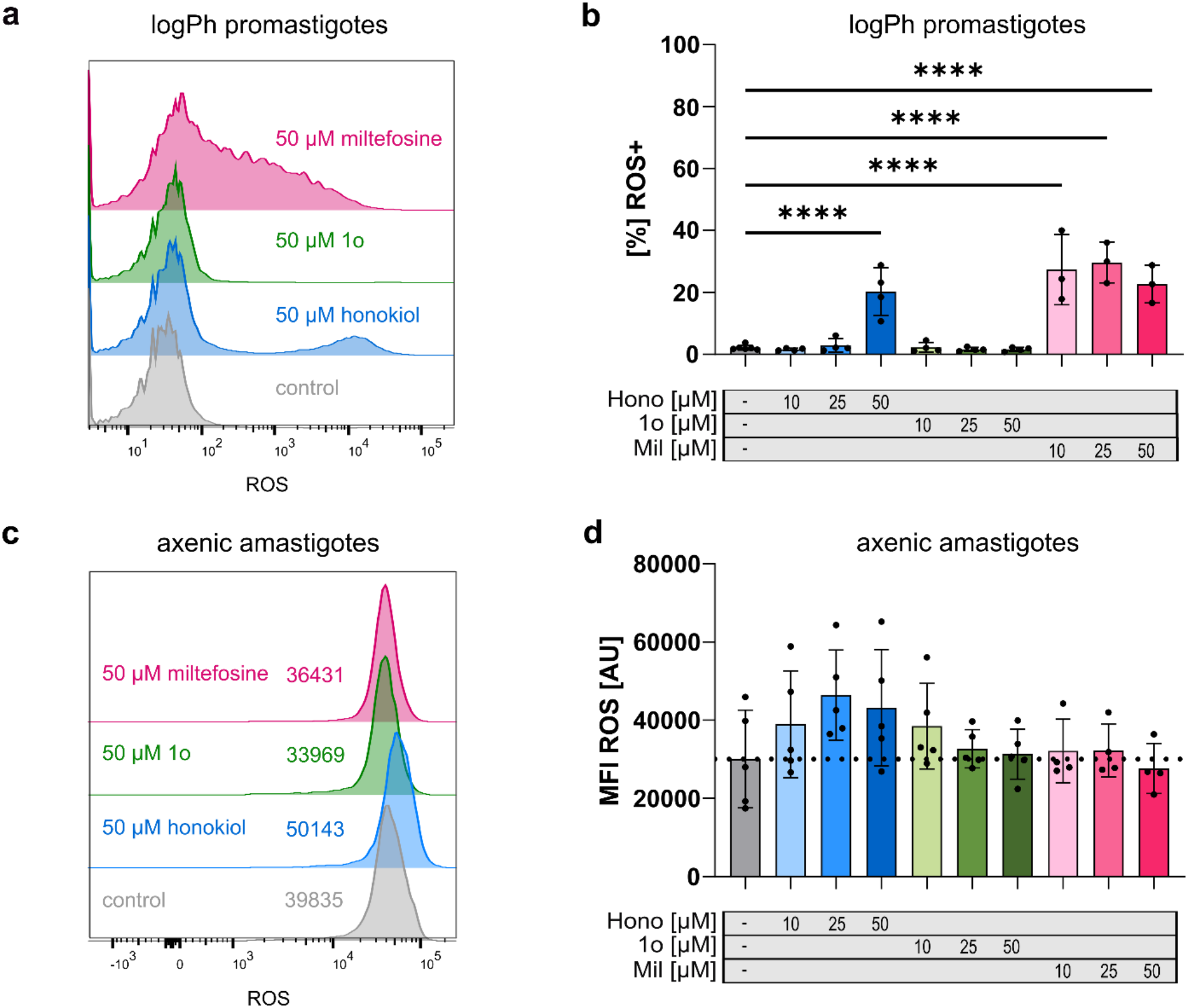
Induction of reactive oxygen species in *L. major* upon treatment with honokiol. *L. major^DsRed^* logarithmic phase promastigotes (**a, b**) or axenic amastigotes (**c, d**) were treated with indicated concentrations of honokiol (Hono), compound 1o or miltefosine (Mil) for 3 h. After staining with 1 μM of the ROS sensor H_2_DCFDA, the share (**b**) or the mean fluorescence intensity of ROS-positive parasites (**a, c, d**) were determined by flow cytometry.

Taken together, a common feature pharmacophore model based on arylmethylamino steroids led to the identification of various drugs or compounds from an FDA-approved Drug Library which show antileishmanial activity while having little cytotoxic effects on human host macrophages. One of these compounds, honokiol, effectively impairs intracellular parasite growth for different *Leishmania* species, most likely by inducing mitochondrial dysfunction.

## Discussion

Drug development against *Leishmania* is hampered due to the intracellular localization of these eukaryotic parasites in established mammalian infections. Antileishmanial drugs have to pass the macrophage, the phagolysosome and the amastigote membrane in order to reach the intracellular target. Thus, using an amastigote model for initial phenotypic identification of antileishmanial activity of compounds can be used to point out promising candidates and to validate and evaluate the prediction model accuracy. Screening approved drug libraries for novel antileishmanials is beneficial as pharmacokinetical and pharmacodynamical properties of the compounds are already characterized for the vast majority of cases. This facilitates potential repurposing of drugs approved for various indications. However, binding of such compounds to their mammalian targets can reduce intracellular availability to excerpt antileishmanial effects and can promote cytotoxicity and side effects if higher concentrations are required. Thus, identification of a compound with a high selectivity for *Leishmania* is needed.

Compounds predicted by the here applied pharmacophore model yielded exceptional hit rate on axenic parasites, although the model initially was based on antiplasmodial activity data. Among the 24 selected compounds derived from the APExBIO DiscoveryProbe™ FDA-approved Drug Library, distinct clusters or classes of inhibitors were observed. Of the three anti-histamines, rupatadine fumarate and desloratadine were active on *L. major* promastigotes but bepostatine was inactive. Piroxicam, tenoxicam and lornoxicam, as prostaglandin G/H synthase inhibitors of the oxicam class, have a highly similar structure but differ in their activity on axenic amastigotes which may be mediate by the differing residues. The prostaglandin G/H synthase inhibitor honokiol affected viability of both *Leishmania* life-cycle stages whereas nabumetone was not active on any *L. major* life stage. Quinacrine is known as antimalarial and anthelminthic agent and also exhibited effects against *L. major* promastigotes [24]. Revisiting the pharmacophore model by including compound activity data on *Leishmania* can give valuable insight into critical interactions of residues required for antileishmanial activity and can be used to refine predictions by the QSAR model. Thus, this pipeline is a highly attractive way to rationally identify high-potential candidates for drug repurposing.

For the seven selected drugs with antileishmanial activity, target plasma levels or routine administrations for their initial indication are usually below EC_50_ values measured for axenic *L. major* amastigotes but leishmanial targets for most of the selected compounds remain elusive. Casein kinase II, inhibited by silmitasertib, has many homologous proteins in *Leishmania*, making them potential targets. Other parasite kinases such as cyclin-dependent kinase 12 are established drug targets with a specific inhibitor progressing into clinical phase I [50, 51].

The proteasome might be the most validated drug target for trypanosomatids [44] and inhibitors have been previously characterized for their highly potent leishmanicidal activity and progressed into clinical trial phases I and IIa [51–53]. Interestingly, they also act via inhibition of the β5 site similar to ixazomib, the active form of MLN9708 [41]. Nevertheless, in our experimental setup, MLN9708 revealed strong toxicity on host macrophages when viability was measured by flow cytometry.

Several pharmacophore-derived compounds were previously described to be antipathogenic but only adapalene has been shown to have antileishmanial activity [30]. With its routine application as topical treatment, adapalene could be an easily accessible and applicable therapy against lesions of cutaneous leishmaniasis. However, it failed to reduce intracellular *L. major* infection rates and parasite burden in our infection model and is therefore not suitable for treatment of established *Leishmania* infections. Similarly, we found lornoxicam to selectively affect *L. major* amastigote viability without major cytotoxic effects in the tested concentration range. Yet, it did not impair intracellular parasite growth. Nevertheless, adapalene and lornoxicam might be interesting candidates for further modification in order to improve their intracellular antileishmanial capacities, though, this would withdraw the advantages of drug repurposing.

In the past, the compound honokiol has gained considerable scientific attention as it shows effects on various biological systems and is investigated for the treatment of neurological, inflammatory or metabolic conditions as well as for treatment of cancer or infections [54]. Regarding parasitic infections, honokiol has been found to be effective against several helminths, with an EC_50_ of 8.13 µM for *Ascaris suum* [55] or the protozoan parasite *Cryptocaryon irritans* in fish [32]. Although mainly extracted from *Magnolia officinalis* or *grandiflora* , honokiol from *Machilus thunbergii* has been shown to affect the viability of *Trypanosoma brucei* (EC_50_: 8,76 µM) over human cell lines (EC_50_: >37.5 µM) [56]. These results are within the same range of the effective concentrations measured by us for *Leishmania major* (EC_50_: 3.75 µM (promastigotes), 11.59 µM (axenic amastigotes) or for human primary macrophages EC_50_: 51.09 µM). Because we found ROS species to be increased in Leishmania upon honokiol treatment, we assume that honokiol impairs the mitochondrial respiratory chain activity [57].

Besides its direct effect on parasites, honokiol was the only tested compound with an activity on intracellular *Leishmania*. Additionally, application of honokiol varies from topical to systemic treatment, making it an interesting candidate. Since we could observe antileishmanial activity against *L. major* as well as *L. donovani*, different routes of application could be chosen, depending on the causative species. Moreover, the reduced relative parasite burden in *L. major* as well as *L. donovani* infected hMDM indicates that honokiol may bind to a conserved target. Nevertheless, the exact mechanism remains elusive.

In untreated *L. major-*infected macrophages, absolute parasite burden increases over time due to parasite proliferation. For honokiol-treated and infected macrophages, the absolute parasite burden remained constant from the 24 h to the 72 h timepoint, hinting to a suppression of parasite proliferation. However, this does not exclude cell death induction in parasites, as honokiol might kill some of the proliferated *L. major*. In line with this, honokiol was shown to suppress proliferation and to induce apoptosis of human cancer cells [58]. In contrast to *L. major, L. donovani*-infected macrophages did not show an increase in parasite burden during the course of infection. This could be a result of non-proliferating parasites within their host cells or of a balance between proliferation and parasite cell death. Nevertheless, the reduction of absolute parasite burden indicates intracellular *L. donovani* killing upon the application of honokiol.

## Conclusions

In this study, we show that using a pharmacophore model for the prediction of potential antileishmanial drugs is a promising approach to narrow down possible candidates. Using this model based on the antiplasmodial effects of arylmethylamino steroids, we were able to identify 13 out of 24 compounds that showed direct antileishmanial activity, with seven compounds being active on *Leishmania* axenic amastigotes. An *in vitro* human primary macrophage infection model revealed honokiol to effectively reduce established infections caused by different *Leishmania* species. Increased amounts of ROS in the honokiol-treated parasites strongly point to honokiol’s known impairment of the mitochondrial electron chain. Further investigations on save and effective administration routes of honokiol in *in vivo* studies may confirm honokiol as a potent drug for the treatment of leishmaniasis or pan-parasitic infections.

## List of abbreviations

CC_50_: half-maximal cytotoxic concentration
ctrl: control
DMSO: dimethyl sulfoxide
DsRed: red fluorescent protein from *Discosoma spec*
EC_50_: half-maximal effective concentration
FCS: fetal calf serum
GM-CSF: granulocyte-macrophage colony stimulating factor
hMDM: human monocyte-derived macrophages
IC_50_: half-maximal inhibitory concentration
*L.*: *Leishmania*
*Lm*: *Leishmania major*
*Ld*: *Leishmania donovani*
logPh: logarithmic phase Leishmania promastigotes
MES: 2-(N-morpholino) ethanesulfonic acid
MFI: mean fluorescence intensity
MOI: multiplicity of infection
MTT: 3-(4,5-dimethylthiazol-2-yl)-2,5-diphenyltetrazoliumbromid
PBMC: peripheral blood mononuclear cells
pi: post infection
pt: post treatment
QSAR: quantitative structure-activity relation
ROS: reactive oxygen species
SI: selectivity index

## Declarations

### Ethics approval and consent to participate

For working with human PBMC, we obtained buffy coats of anonymized blood donors from the blood donation center (DRK-Blutspendedienst Hessen GmbH), Frankfurt am Main, Germany, which did not require approval by an Ethics committee.

## Consent for publication

Not applicable

## Availability of data and materials

The datasets used, generated, and/or analyzed during the current study are either provided in the article or are available from the corresponding author on reasonable request.

## Competing interests

The authors declare that they have no competing interests.

## Funding

This work was supported by LOEWE-Zentrum DRUID (D3 and B3 to GvZ; C5 and “core facility cluster drug development” as well as Flex Fund to GvZ and JG). The funders had no role in study design, data collection and analysis, decision to publish, or preparation of the manuscript.

## Authors’ contributions

SMS conceptualized and supervised the project, established methods, generated and analyzed datasets on antileishmanial and cytotoxic effects of compound 1o as well as on its effect on infected macrophages, prepared figures and wrote the original version of the manuscript.

MK generated the pharmacophore model based on arylmethylamino steroids and screened the APExBIO DiscoveryProbe™ FDA-approved Drug Library for potential compound hits.

HB generated and analyzed datasets on the antileishmanial activity and cytotoxicity of selected pharmacophore model-derived compounds.

BW generated and analyzed datasets on the effect of compound 1o and pharmacophore model-derived compounds on *L. donovani*-infected macrophages as well as the for the measurement of ROS species in *L. major*

SW generated and analyzed datasets on the effect of selected pharmacophore model-derived compounds on *L. major*-infected macrophages.

MSP generated datasets on the comparison of *L. major* and *L. donovani* infection in human macrophages edited the manuscript, prepared figures.

KB conceptualized, administered and supervised the project; wrote and edited the manuscript. JG revised the manuscript, acquired funding.

GvZ conceptualized, administered and supervised the project, acquired funding revised the manuscript.

All authors reviewed the manuscript.

## References

1. Reithinger R, Dujardin J-C, Louzir H, Pirmez C, Alexander B, Brooker S. Cutaneous leishmaniasis. Lancet Infect Dis. 2007;7:581–96. doi:10.1016/S1473-3099(07)70209-8.

2. World Health Organization. Leishmaniasis Fact Sheet. 2023. https://www.who.int/news-room/fact-sheets/detail/leishmaniasis. Accessed 5 Jun 2025.

3. Tiuman TS, Santos AO, Ueda-Nakamura T, Filho BPD, Nakamura CV. Recent advances in leishmaniasis treatment. Int J Infect Dis. 2011;15:e525–32. doi:10.1016/j.ijid.2011.03.021.

4. Meyerhoff A. U.S. Food and Drug Administration approval of AmBisome (liposomal amphotericin B) for treatment of visceral leishmaniasis. Clin Infect Dis. 1999;28:42–8; discussion 49-51. doi:10.1086/515085.

5. Sundar S, Rosenkaimer F, Makharia MK, Goyal AK, Mandal AK, Voss A, et al. Trial of oral miltefosine for visceral leishmaniasis. Lancet. 1998;352:1821–3. doi:10.1016/S0140-6736(98)04367-0.

6. Sundar S, Jha TK, Thakur CP, Engel J, Sindermann H, Fischer C, et al. Oral miltefosine for Indian visceral leishmaniasis. N Engl J Med. 2002;347:1739–46. doi:10.1056/NEJMoa021556.

7. DeSouza-Vieira T, Pretti MAM, Lima Gomes PS, Paula-Neto HA, Goundry A, Nascimento MT, et al. Functional plasticity shapes neutrophil response to Leishmania major infection in susceptible and resistant strains of mice. PLOS Pathogens. 2024;20:e1012592. doi:10.1371/journal.ppat.1012592.

8. Carnielli JBT, Crouch K, Forrester S, Silva VC, Carvalho SFG, Damasceno JD, et al. A Leishmania infantum genetic marker associated with miltefosine treatment failure for visceral leishmaniasis. eBioMedicine. 2018;36:83–91. doi:10.1016/j.ebiom.2018.09.029.

9. Carnielli JBT, Monti-Rocha R, Costa DL, Molina Sesana A, Pansini LNN, Segatto M, et al. Natural Resistance of Leishmania infantum to Miltefosine Contributes to the Low Efficacy in the Treatment of Visceral Leishmaniasis in Brazil. Am J Trop Med Hyg. 2019;101:789–94. doi:10.4269/ajtmh.18-0949.

10. Younis BM, Mudawi Musa A, Monnerat S, Abdelrahim Saeed M, Awad Gasim Khalil E, Elbashir Ahmed A, et al. Safety and efficacy of paromomycin/miltefosine/liposomal amphotericin B combinations for the treatment of post-kala-azar dermal leishmaniasis in Sudan: A phase II, open label, randomized, parallel arm study. PLOS Neglected Tropical Diseases. 2023;17:e0011780. doi:10.1371/journal.pntd.0011780.

11. Soni M, Pratap JV. Development of Novel Anti-Leishmanials: The Case for Structure-Based Approaches. Pathogens. 2022;11:950. doi:10.3390/pathogens11080950.

12. Russell CN, Carter JL, Borgia JM, Bush J, Calderón F, Gabarró R, et al. Bromodomain Factor 5 as a Target for Antileishmanial Drug Discovery. ACS Infectious Diseases. 2023;9:2340–57. doi:10.1021/acsinfecdis.3c00431.

13. Gomes PS, Carneiro MPD, Machado PdA, Andrade-Neto VV de, Da Fonseca-Martins AM, Goundry A, et al. Subtilisin of Leishmania amazonensis as Potential Druggable Target: Subcellular Localization, In Vitro Leishmanicidal Activity and Molecular Docking of PF-429242, a Subtilisin Inhibitor. Current Issues in Molecular Biology. 2022;44:2089–106. doi:10.3390/cimb44050141.

14. Braillard S, Keenan M, Breese KJ, Heppell J, Abbott M, Islam R, et al. DNDI-6174 is a preclinical candidate for visceral leishmaniasis that targets the cytochrome bc1. Sci Transl Med. 2023;15:eadh9902. doi:10.1126/scitranslmed.adh9902.

15. Corpas-Lopez V, Moniz S, Thomas M, Wall RJ, Torrie LS, Zander-Dinse D, et al. Pharmacological Validation of N-Myristoyltransferase as a Drug Target in Leishmania donovani. ACS Infectious Diseases. 2019;5:111–22. doi:10.1021/acsinfecdis.8b00226.

16. Drugs for Neglected Diseases initiative. Disease Factsheet Leishmaniasis. 2023. https://dndi.org/wp-content/uploads/2024/09/DNDi-Factsheet-Visceral-Leishmaniasis-2023.pdf.

17. Krieg R, Jortzik E, Goetz A-A, Blandin S, Wittlin S, Elhabiri M, et al. Arylmethylamino steroids as antiparasitic agents. Nat Commun. 2017;8:14478. doi:10.1038/ncomms14478.

18. Li X, Yuan Z, Wang Y, Wang W, Shi J. Recent advances of honokiol : pharmacological activities, manmade derivatives and structure-activity relationship. Eur J Med Chem. 2024;272:116471. doi:10.1016/j.ejmech.2024.116471.

19. van Zandbergen G, Hermann N, Laufs H, Solbach W, Laskay T. Leishmania Promastigotes Release a Granulocyte Chemotactic Factor and Induce Interleukin-8 Release but Inhibit Gamma Interferon-Inducible Protein 10 Production by Neutrophil Granulocytes. Infect Immun. 2002;70:4177–84. doi:10.1128/IAI.70.8.4177-4184.2002.

20. Wenzel UA, Bank E, Florian C, Förster S, Zimara N, Steinacker J, et al. Leishmania major parasite stage-dependent host cell invasion and immune evasion. FASEB J. 2012;26:29–39. doi:10.1096/fj.11-184895.

21. Crauwels P, Bohn R, Thomas M, Gottwalt S, Jäckel F, Krämer S, et al. Apoptotic-like Leishmania exploit the host’s autophagy machinery to reduce T-cell-mediated parasite elimination. Autophagy. 2015;11:285–97. doi:10.1080/15548627.2014.998904.

22. Kirstgen M, Müller SF, Lowjaga, Kira Alessandra Alicia Theresa, Goldmann N, Lehmann F, Alakurtti S, et al. Identification of Novel HBV/HDV Entry Inhibitors by Pharmacophore- and QSAR-Guided Virtual Screening. Viruses. 2021;13:1489. doi:10.3390/v13081489.

23. Blum L, Ulshöfer T, Henke M, Krieg R, Berneburg I, Geisslinger G, et al. The immunomodulatory potential of the arylmethylaminosteroid sc1o. J Mol Med. 2021;99:261–72. doi:10.1007/s00109-020-02024-4.

24. Knox C, Wilson M, Klinger CM, Franklin M, Oler E, Wilson A, et al. DrugBank 6.0: the DrugBank Knowledgebase for 2024. Nucleic Acids Res. 2024;52:D1265–D1275. doi:10.1093/nar/gkad976.

25. Erb K, Klipping C, Duijkers I, Pechstein B, Schueler A, Hermann R. Pharmacodynamic effects and plasma pharmacokinetics of single doses of cetrorelix acetate in healthy premenopausal women. Fertil Steril. 2001;75:316–23. doi:10.1016/s0015-0282(00)01702-7.

26. Olivennes F, Belaisch-Allart J, Emperaire JC, Dechaud H, Alvarez S, Moreau L, et al. Prospective, randomized, controlled study of in vitro fertilization-embryo transfer with a single dose of a luteinizing hormone-releasing hormone (LH-RH) antagonist (cetrorelix) or a depot formula of an LH-RH agonist (triptorelin). Fertil Steril. 2000;73:314–20. doi:10.1016/s0015-0282(99)00524-5.

27. Bareggi SR, Gambaro V, Valenti M, Benvenuti C. Absorption of oral lornoxicam in healthy volunteers using a granular formulation in comparison with standard tablets. Arzneimittelforschung. 1997:E755.

28. Balfour JA, Fitton A, Barradell LB. Lornoxicam. A review of its pharmacology and therapeutic potential in the management of painful and inflammatory conditions. Drugs. 1996;51:639–57. doi:10.2165/00003495-199651040-00008.

29. FDA. Approved Drug Products: Differin (adapalene) gel: FDA; 2012.

30. Mesa CV, Blandón GA, Muñoz DL, Muskus CE, Flórez AF, Ochoa R, et al. In Silico Screening of Potential Drug with Antileishmanial Activty and Validation of their Activity by in Vitro and in Vivo Studies. JCCE 2015. doi:10.17265/1934-7375/2015.06.002.

31. Shroot B, Michel S. Pharmacology and chemistry of adapalene. J Am Acad Dermatol. 1997;36:S96–103. doi:10.1016/s0190-9622(97)70050-1.

32. Zhao Z-C, Jiang M-Y, Huang J-H, Lin C, Guo W-L, Zhong Z-H, et al. Honokiol induces apoptosis-like death in Cryptocaryon irritans Tomont. Parasites Vectors. 2023;16:287. doi:10.1186/s13071-023-05910-1.

33. Ho KY, Tsai CC, Chen CP, Huang JS, Lin CC. Antimicrobial activity of honokiol and magnolol isolated from Magnolia officinalis. Phytother Res. 2001;15:139–41. doi:10.1002/ptr.736.

34. Fried LE, Arbiser JL. Honokiol, a multifunctional antiangiogenic and antitumor agent. Antioxid Redox Signal. 2009;11:1139–48. doi:10.1089/ars.2009.2440.

35. Katiyar S, Prakash S. Pharmacological profile, efficacy and safety of rupatadine in allergic rhinitis. Prim Care Respir J. 2009;18:57–68. doi:10.3132/pcrj.2008.00043.

36. Tian X, Ma W, Yusuf B, Su B, Hu J, Zhang T. Assessment of the Efficacy of the Antihistamine Drug Rupatadine Used Alone or in Combination against Mycobacteria. Pharmaceutics 2024. doi:10.3390/pharmaceutics16081049.

37. Xavier RP, Mengarda AC, Silva MP, Roquini DB, Salvadori MC, Teixeira FS, et al. H1-antihistamines as antischistosomal drugs: in vitro and in vivo studies. Parasites Vectors. 2020;13:278. doi:10.1186/s13071-020-04140-z.

38. Merlos M, Giral M, Balsa D, Ferrando R, Queralt M, Puigdemont A, et al. Rupatadine, a New Potent, Orally Active Dual Antagonist of Histamine and Platelet-Activating Factor (PAF). The Journal of Pharmacology and Experimental Therapeutics. 1997;280:114–21. doi:10.1016/s0022-3565(24)36413-4.

39. Masłyk M, Janeczko M, Martyna A, Kubiński K. CX-4945: the protein kinase CK2 inhibitor and anti-cancer drug shows anti-fungal activity. Mol Cell Biochem. 2017;435:193–6. doi:10.1007/s11010-017-3068-z.

40. Hwang DW, So KS, Kim SC, Park K-M, Lee Y-J, Kim S-W, et al. Autophagy Induced by CX-4945, a Casein Kinase 2 Inhibitor, Enhances Apoptosis in Pancreatic Cancer Cell Lines. Pancreas. 2017;46:575–81. doi:10.1097/MPA.0000000000000780.

41. Merlini G, Sanchorawala V, Zonder JA, Kukreti V, Schonland SO, Jaccard A, et al. MLN9708, a Novel, Investigational Oral Proteasome Inhibitor, in Patients with Relapsed or Refractory Light-Chain Amyloidosis (AL): Results of a Phase 1 Study. Blood. 2012;120:731. doi:10.1182/blood.V120.21.731.731.

42. Aderanti T, Marshall JM, Thekkiniath J. Effect of protease inhibitors on the intraerythrocytic development of Babesia microti and Babesia duncani, the causative agents of human babesiosis. J Eukaryot Microbiol. 2025;72:e13064. doi:10.1111/jeu.13064.

43. Gupta N, Hanley MJ, Xia C, Labotka R, Harvey RD, Venkatakrishnan K. Clinical Pharmacology of Ixazomib: The First Oral Proteasome Inhibitor. Clin Pharmacokinet. 2019;58:431–49. doi:10.1007/s40262-018-0702-1.

44. Khare S, Nagle AS, Biggart A, Lai YH, Liang F, Davis LC, et al. Proteasome inhibition for treatment of leishmaniasis, Chagas disease and sleeping sickness. Nature. 2016;537:229–33. doi:10.1038/nature19339.

45. Nühs A, Rycker M de, Manthri S, Comer E, Scherer CA, Schreiber SL, et al. Development and Validation of a Novel Leishmania donovani Screening Cascade for High-Throughput Screening Using a Novel Axenic Assay with High Predictivity of Leishmanicidal Intracellular Activity. PLOS Neglected Tropical Diseases. 2015;9:e0004094. doi:10.1371/journal.pntd.0004094.

46. Mao R-W, He S-P, Lan J-G, Zhu W-Z. Honokiol ameliorates cisplatin-induced acute kidney injury via inhibition of mitochondrial fission. Br J Pharmacol. 2022;179:3886–904. doi:10.1111/bph.15837.

47. Grandi M, Boldrin F, Risato G, Grillini S, Tiso N, Argenton F, et al. Honokiol blocks tumor development and metastasis through mitochondrion-targeted effects. Cell Death Dis. 2026;17:186. doi:10.1038/s41419-026-08441-6.

48. Clos J, Grünebast J, Holm M. Promastigote-to-Amastigote Conversion in Leishmania spp.-A Molecular View. Pathogens. 2022;11:1052. doi:10.3390/pathogens11091052.

49. Khan YA, Andrews NW, Mittra B. ROS regulate differentiation of visceralizing Leishmania species into the virulent amastigote form. Parasitol Open 2018. doi:10.1017/pao.2018.15.

50. Wyllie S, Thomas M, Patterson S, Crouch S, Rycker M de, Lowe R, et al. Cyclin-dependent kinase 12 is a drug target for visceral leishmaniasis. Nature. 2018;560:192–7. doi:10.1038/s41586-018-0356-z.

51. Drugs for Neglected Diseases initiative. R&D Portfolio. 2024. https://dndi.org/wp-content/uploads/2025/01/DNDi-RD-Portfolio-December-2024.pdf. Accessed 6 Jun 2025.

52. Wyllie S, Brand S, Thomas M, Rycker M de, Chung C, Pena I, et al. Preclinical candidate for the treatment of visceral leishmaniasis that acts through proteasome inhibition. Proc. Natl. Acad. Sci. U.S.A. 2019;116:9318–23. doi:10.1073/pnas.1820175116.

53. Nagle A, Biggart A, Be C, Srinivas H, Hein A, Caridha D, et al. Discovery and Characterization of Clinical Candidate LXE408 as a Kinetoplastid-Selective Proteasome Inhibitor for the Treatment of Leishmaniases. Journal of Medicinal Chemistry. 2020;63:10773–81. doi:10.1021/acs.jmedchem.0c00499.

54. Rauf A, Olatunde A, Imran M, Alhumaydhi FA, Aljohani ASM, Khan SA, et al. Honokiol: A review of its pharmacological potential and therapeutic insights. Phytomedicine. 2021;90:153647. doi:10.1016/j.phymed.2021.153647.

55. Pan G, Liang C, Staerk D, Christensen LP, Thamsborg SM, Hansen TVA, Williams AR. Magnolol and Honokiol Are Novel Antiparasitic Compounds from Magnolia officinalis That Target the Mitochondrial Electron Transport Chain. ACS Omega. 2025;10:45778–91. doi:10.1021/acsomega.5c06232.

56. Sun YN, No JH, Lee GY, Li W, Yang SY, Yang G, et al. Phenolic Constituents of Medicinal Plants with Activity against Trypanosoma brucei. Molecules. 2016;21:480. doi:10.3390/molecules21040480.

57. Sun L, Liao K, Wang D. Honokiol induces superoxide production by targeting mitochondrial respiratory chain complex I in Candida albicans. PLoS One. 2017;12:e0184003. doi:10.1371/journal.pone.0184003.

58. Yang J, Zou Y, Jiang D. Honokiol suppresses proliferation and induces apoptosis via regulation of the miR-21/PTEN/PI3K/AKT signaling pathway in human osteosarcoma cells. Int J Mol Med. 2018;41:1845–54. doi:10.3892/ijmm.2018.3433.

